# A druggable allosteric switch in Aurora kinase A controls ubiquitination of Myc by the SCF^fbxw7^ ubiquitin ligase

**DOI:** 10.64898/2026.12.04.771410

**Authors:** Katie M. Dunleavy, Jason C. Jones, Kaitlin M. Beel, Liam P. Fawcett, Michael F. Gekht, Dustin A. Traffie, Nidhi Joshi, Richard Bayliss, Michael J. Sheedlo, Nicholas M. Levinson

## Abstract

The proto-oncogene Myc is dysregulated in a wide variety of human cancers. In cancer cells, the protein kinase Aurora A binds directly to Myc protein and blocks its ubiquitination by the SCF^fbxw7^ ubiquitin ligase, protecting Myc from degradation by the proteasome. This protection is independent of Aurora A kinase activity, and the mechanism remains unknown. Using cryogenic electron microscopy and biochemical assays, we show that Myc recruits Aurora A to the SCF^fbxw7^ ubiquitin ligase complex, where it mediates insertion of Aurora A between the Fbxw7 and Cul1 subunits of the ligase, locking the winged-helix B (WHB) domain of Cul1, essential for priming ubiquitination, in a single conformation. Engagement requires an allosteric switch of Aurora A’s activation loop to accommodate the WHB domain. This switch is triggered by Myc itself, which binds to Aurora A in a manner that closely resembles the Aurora A activator protein Tpx2. Myc thus hijacks a core allosteric mechanism normally used to control kinase activity and repurposes it to prevent its own ubiquitination and degradation.

## Main

The Myc family of transcription factors, c-Myc, N-Myc and L-Myc, are central control genes regulating the proliferation of eukaryotic cells by enhancing expression of a wide range of genes. Myc proteins contain a C-terminal DNA binding domain targeting them to gene promoters^1^, and a largely unstructured N-terminal transactivation domain that includes a series of conserved Myc-boxes (MBI-MBIV) that recruit transcriptional co-activators^2^. Disruption of Myc regulation is a hallmark of human cancer, with c-Myc expression dysregulated in a wide range of cancers^3^ and N-Myc amplification an established driver of neuroblastoma^4^, medulloblastoma and neuroendocrine prostate cancer^5^. L-Myc has also been associated with cancer, although it is less well studied than the other family members. Despite their cancer relevance, development of therapeutics targeting Myc proteins has been complicated by the lack of druggable pockets.

Myc proteins are unstable and rapidly degraded by the ubiquitin proteasome system, with a half-life in normal cells of 20-30 minutes^6^. Degradation is triggered by dual phosphorylation of T58 and S62 within a degron sequence in the Myc-box I (MBI) segment, which is mediated by ERK and GSK3β kinases^7^. The resulting phosphodegron is recognized with high affinity by the tumor suppressor Fbxw7^8-10^, a substrate receptor for Skp1-Cul1-Fbox (SCF) ubiquitin ligase complexes. SCF complexes belong to the Cullin-RING ligase family of ubiquitin E3 ligases, which play central roles in regulating protein degradation by mediating the final step in a ubiquitination cascade^11^. In this cascade, a ubiquitin-activating enzyme (E1) activates and transfers ubiquitin to a ubiquitin-conjugating enzyme (E2), which is used by the ubiquitin ligase (E3) to mediate ubiquitin transfer to a bound substrate. Myc-bound SCF complexes utilize the E2 Cdc34 to generate K48-linked poly-ubiquitin chains on Myc^12^, targeting Myc to the proteasome for degradation.

In Myc-overexpressing cancer cells, the protein kinase Aurora A plays a key role in suppressing the Myc degradation pathway described above. The canonical functions of Aurora A are in mitosis, where it regulates mitotic entry and centrosome maturation and promotes mitotic spindle assembly through its interaction with the spindle assembly factor Tpx2^13,14^. However, in interphase cells a nuclear pool of Aurora A interacts with Myc proteins. In N-Myc-overexpressing neuroblastoma cells, Aurora A forms complexes with both N-Myc and Fbxw7, disrupting N-Myc ubiquitination and maintaining the high N-Myc protein levels that drive cell proliferation^15^.

Mutations of N-Myc T58 and S62 disrupt Aurora A binding, highlighting crosstalk between the recognition of N-Myc by Aurora A and by Fbxw7. Similarly, in Myc-driven liver cancer, Aurora A forms a complex with the pool of Myc phosphorylated on T58 and S62, and disruption of this complex blocks Myc-dependent cell proliferation^16^. These studies indicate that Aurora A selectively targets the pool of Myc that has been marked for degradation, and in the process associates with some components of the ubiquitination machinery, but the precise composition of these complexes, and how Aurora A subverts the ubiquitination of Myc, remain unknown.

A notable feature of the Myc-stabilizing function of Aurora A is that it does not require the catalytic activity of the kinase^15^. Aurora A is a dynamic enzyme, with the catalytic Asp-Phe-Gly (DFG) motif, and the activation loop, which follows the DFG motif in the primary sequence, adopting a range of conformations in solution^17-19^. Activation by Tpx2 involves a conformational switch in which the DFG motif is locked in the active (DFG-in) conformation and the activation loop is fully extended to provide a surface for the binding of substrates^14^. Interestingly, ATP-competitive Aurora A inhibitors that do not induce conformational changes have no effect on the interaction of Aurora A with Myc^15,16,20^. In contrast, conformation-altering Aurora A inhibitors like MLN8237 and CD532, which induce inactive conformations of the DFG motif and/or activation loop, can displace Aurora A from Myc. These inhibitors restore Myc ubiquitination and degradation, kill cancer cells^16,20,21^, and can prolong survival in a mouse model of Myc-driven liver cancer^16^. These observations raise the appealing prospect of developing cancer therapeutics that allosterically block Aurora A’s stabilizing role and restoring Myc ubiquitination and degradation, but structural information on the target complex is needed for a better understanding of the nature of the required conformational change.

### Aurora A engages the SCF^fbxw7^ ubiquitin ligase complex through extensive interactions bridging Fbxw7 and Cul1

Previous data point to the formation of a higher-order complex between Aurora A, Myc and components of the SCF ubiquitination machinery. In a FRET-based competition experiment, unlabeled Fbxw7 failed to displace acceptor-labeled Aurora A from donor-labeled T58,S62-phosphorylated Myc despite binding with 10-20 nM affinity^10^, demonstrating that Myc can bind both Fbxw7 and Aurora A simultaneously (Figure 1a,b). *In vitro* Myc ubiquitination assays confirmed that Aurora A inhibited ubiquitination of both c-Myc and N-Myc by SCF^fbxw7^ (Figure 1c). To test if Myc can recruit Aurora A into assembled SCF^fbxw7^ complexes we reconstituted SCF^fbxw7^ complexes from purified Cul1, Rbx1, Skp1 and Fbxw7 subunits and incubated these complexes with saturating concentrations of a T58,S62-phosphorylated construct of Myc spanning residues 1-150 (“_pp_Myc^1-150^”), which encompasses the MB0, MBI and MBII segments of the transactivation domain shown to interact with Aurora A^22-24^ (see Figure 1a). When SCF^fbxw7^/Myc complexes were incubated with excess Aurora A and subjected to size exclusion chromatography, Aurora A was retained in the high molecular weight fractions corresponding to intact ligase complexes, albeit at substoichiometric levels indicative of partial dissociation of Aurora A (Figure S1). This is consistent with the micromolar affinity of Aurora A for Myc^22,25^.

**Figure 1.**
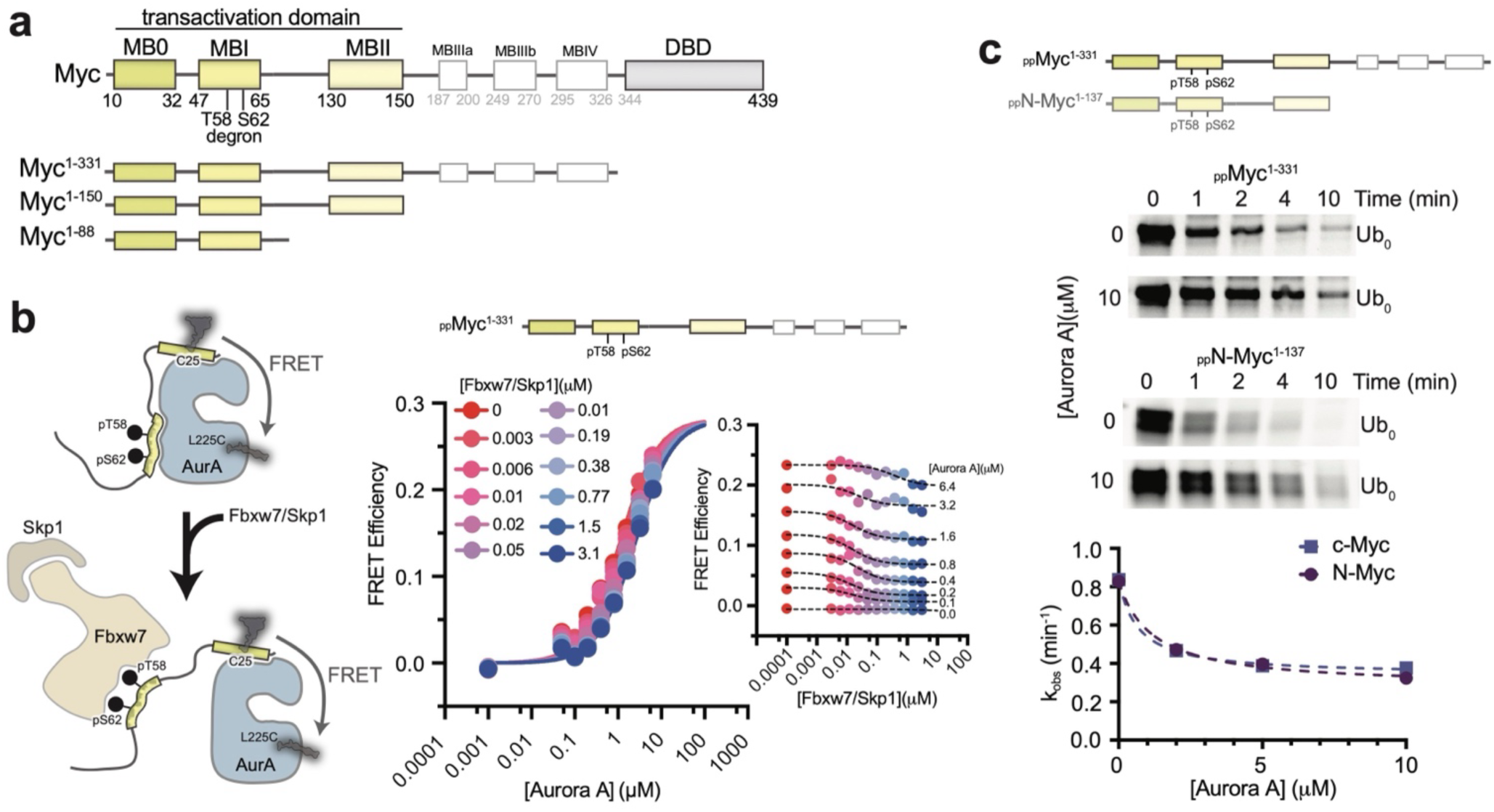
Aurora A binds Myc and Fbxw7 simultaneously and blocks Myc ubiquitination by SCF^fbxw7^ in vitro. **a**) Schematics of the Myc constructs used in this study. **b**) Schematic (left) and data (right) for FRET-based competition experiments measuring binding of Dabcyl-labeled Aurora A to A488-labeled _pp_Myc^1-331^ in the presence of different concentrations of unlabeled Fbxw7/Skp1. FRET data are plotted as a function of Aurora A in the main panel and were fit to a 1:1 binding model. Values represent mean ± s.d.; n=3. The inset shows the FRET data plotted as a function of Fbxw7/Skp1 concentration. **c**) Ubiquitination assays (top panel) demonstrating ubiquitin transfer to A488-labeled _pp_Myc^1-331^ (top) and _pp_N-Myc^1-137^ (bottom) catalyzed by SCF^fbxw7^, and UbcH5 and Cdc34 E2 enzymes, showing the unmodified Myc and N-Myc substrates (Ub0). Integrated band intensities were fit to a single exponential decay model and observed rates plotted as a function of Aurora A concentration (bottom panel).

SCF^fbxw7^/Myc/Aurora A samples isolated by size exclusion chromatography were supplemented with excess Aurora A prior to imaging and single particle analysis by cryogenic electron microscopy (Cryo-EM). The resulting Cryo-EM data revealed two distinct subpopulations of SCF^fbxw7^ complexes: complexes bound to Myc but lacking Aurora A (“SCFM” complexes) and less abundant complexes with additional density corresponding to the Aurora A kinase domain (“SCFMA” complexes). For example, in a representative dataset (Dataset 1 in Figure S3), 93.7% of complexes were SCFM and 6.3 % SCFMA particles. 3D classification and refinement yielded SCFM and SCFMA maps of 3.1 Å and 4.1 Å resolution, respectively, allowing docking and refinement of all structured domains in both complexes, with the exception of the Rbx1 RING domain, which was too flexible to be well resolved in either structure (Figure S2-S8 and Table 1).

The SCFM structure is similar to previously reported structures of SCF complexes. When compared to the structure of the SCF complex with the substrate receptor βTrCP^26^ instead of Fbxw7, the shared Skp1-Cul1-Rbx1 components have a backbone RMSD value of 1.8 Å (Figure 2a). The highest resolution obtained within the map was situated within the N-terminal domain of Cul1, the α-helical scaffold protein that connects the Skp1/Fbxw7 substrate receptor module on one side of the complex and the Rbx1 subunit on the other, forming a horseshoe-shaped architecture. The two functional ends of the complex, corresponding to the Fbxw7 β-propeller domain and the Cul1 C-terminal domain (CTD) and Rbx1, are less well resolved, indicating that they adopt a range of conformations in these complexes (Figure S5). The winged-helix B (WHB) domain within the Cul1 CTD, a key functional element of SCF ligases that plays an integral role in the initial substrate priming ubiquitination by helping to recruit the priming E2^26^, is also poorly ordered. Local refinement of the Fbxw7 β-propeller improved the quality of the corresponding map and allowed the Myc MBI degron segment to be visualized in its binding site, adopting a similar conformation to that seen in the crystal structure of Fbxw7/Skp1 determined with a Myc degron peptide^10^ (Figure 2a, inset, Figure S9).

**Figure 2.**
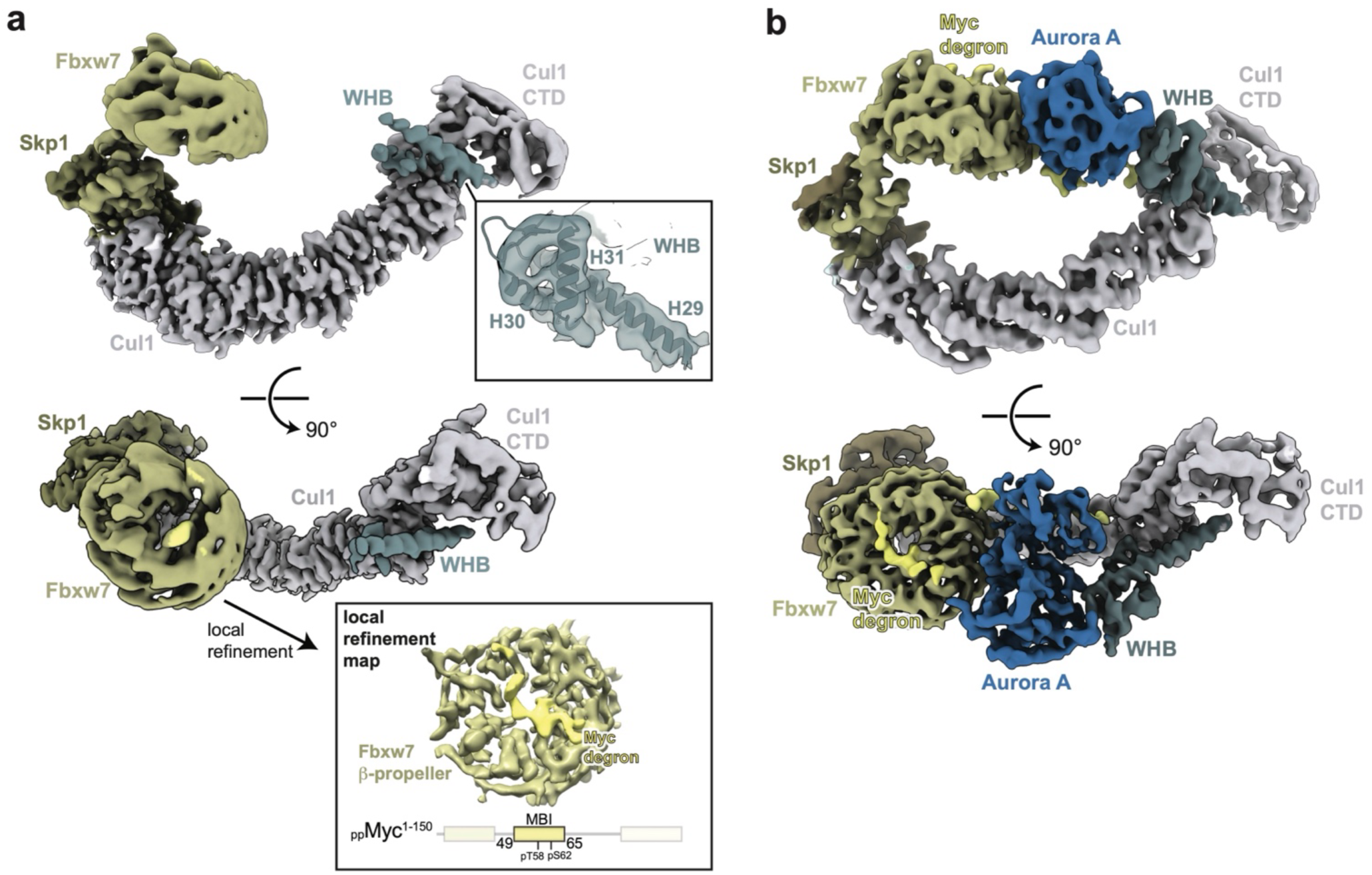
Aurora A engages the SCF^fbxw7^ complex by bridging the β-propeller domain of Fbxw7 and the WHB domain of Cul1. **a**) Overall structure of the SCFM complex, showing side and top views of the consensus map, contoured at a threshold of 0.1. The top inset shows Cryo-EM map around the WHB domain contoured at a lower threshold of 0.05. The bottom inset shows the Cryo-EM map for the β-propeller of Fbxw7 after local refinement, with the Myc MBI degron density highlighted (yellow). **b**) Overall structure of the SCFMA complex showing side and top views, with the map contoured at a threshold of 0.08 and colored as in panel a with Aurora A colored blue.

The overall architecture of the SCFMA complex is similar to the SCFM complex, but with the kinase domain of Aurora A wedged between the Fbxw7 β-propeller domain and the WHB domain of Cul1, bridging these two functional elements of the ligase and forming a closed ring (Figure 2b, Figure S6). To accommodate Aurora A, the β-propeller domain adopts a distinct conformation to that seen in the SCFM complex, rotating about the α-helical linker that connects it to the N-terminal F-box domain (Figure S10). Aurora A is oriented with its active site cleft facing the WHB domain and its back surface facing the β-propeller of Fbxw7. Unlike in the SCFM map, the density for both the WHB domain and Fbxw7 β-propeller is comparatively strong (Figure S6), indicating that Aurora A locks these elements of the ligase complex in a single conformation.

### The WHB domain buries the substrate binding site of Aurora A and induces an allosteric switch to the active conformation

The WHB domain of Cul1 in the SCFMA structure adopts an inactive conformation, similar to that seen in structures of free Cul1^27^, in which its long α-helical connector (H29 in previous literature, referred to hereafter as WHB H29) orients the WHB domain so that its 3-stranded β-sheet (S9-11) impinges on the substrate binding cleft of Aurora A (Figure 3a). Within this cleft, the WHB domain forms interactions with the αG-helix, the αEF helix, and the activation loop of Aurora A that are incompatible with the binding of peptide substrates (Figure 3a, inset).

**Figure 3.**
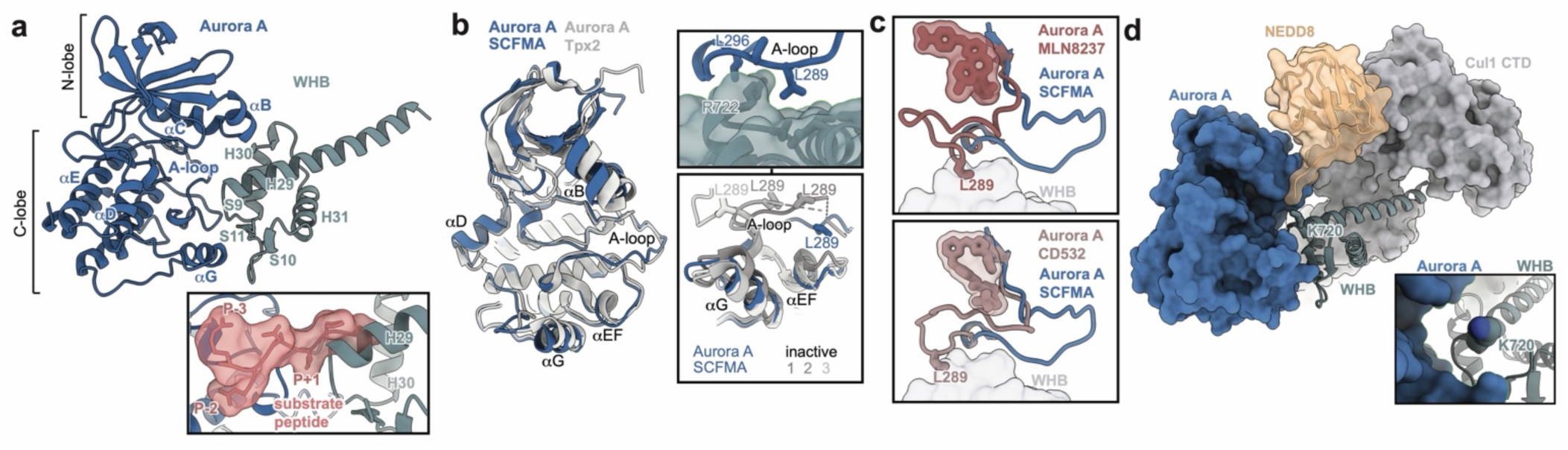
Aurora A engages the WHB domain of Cul1. **a**) Aurora A and the WHB domain from the refined SCFMA model are shown, highlighting the Aurora A/WHB interface. The inset shows a model of Aurora A bound to peptide substrate, obtained by aligning the structure of Protein Kinase A bound to its inhibitor PKI (PDB ID: 1ATP) onto Aurora A. Residues 18-23 of PKI are shown (red), including the P-3 and P-2 arginine residues and the P+1 hydrophobic residue, known to be important specificity determinants^50^. **b**) Comparison of the Aurora A kinase domain conformation observed in the SCFMA structure (blue) and the structure of Aurora A in complex with its activator Tpx2 (light gray). The top inset shows the interaction between the C-terminal end of the activation loop of Aurora A and the WHB domain. The bottom inset shows a comparison of the activation loop conformations in Aurora A bound to Tpx2 (blue) and three inactive conformations in shades of gray (structure 1, apo Aurora A, PDB ID: 1MQ4, structure 2, Aurora A bound to danusertib, PDB ID: 2J50, structure 3, Aurora A bound to CD532, PDB ID: 4J8M). **c**) The conformations of the Aurora A activation loop induced by an analog of MLN8237 (red, top) and by CD532 (pink, bottom) are shown together with the conformation observed in the SCFMA structure (blue). Structures were aligned on the entire kinase domain but only the activation loops of each structure are shown. Aurora A residues that would clash with the WHB domain are highlighted. **d**) Model of the SCFMA structure with neddylated Cul1, created by aligning the WHB domain from the crystal structure of a neddylation intermediate of Cul1 (PDB ID: 4P5O) on the WHB domain of the SCFMA structure. The inset shows an enlarged view of the exposed Cul1 K720 neddylation site in the SCFMA structure.

The activation loop of Aurora A adopts an active conformation in which it is fully extended across the surface of the C-terminal lobe (C-lobe) of the kinase. This conformation is similar to that induced by the Aurora A activator Tpx2 (Figure 3b)^14^. Within the interaction surface, the C-terminal end of the WHBH29 helix and the S9 β-strand that follows it are in direct contact with residues 289-293 of the activation loop, which form the P+1 recognition pocket of the substrate recognition cleft (Figure 3b, upper inset). These interactions are not compatible with inactive states of Aurora A observed in crystal structures, where the activation loop adopts less extended conformations that disassemble the substrate binding cleft^21,28,29^ (Figure 3b, lower inset). This is illustrated by aligning structures of Aurora A bound to MLN8237^30^ or CD532^21^, onto Aurora A in the SCFMA structure, which shows that the inactive conformations induced by inhibitor binding would break the interactions with the WHB domain (Figure 3c). It is important to note that Aurora A does not readily adopt the active conformation without assistance from activating binding partners^14,18^, suggesting that the interaction with the WHB domain is contingent upon an allosteric switch within the kinase.

After assembly, SCF complexes are covalently modified with the ubiquitin-like protein NEDD8 on K720 of the WHB domain (“neddylation”)^31^. In our SCFMA structure, obtained with unmodified Cul1, the K720 residue on the C-terminal end of the WHB H29 helix, is in close proximity to Aurora A but nonetheless solvent exposed (Figure 3d, inset). A model of the SCFMA complex with Cul1 covalently modified with NEDD8 on K720, obtained by aligning the crystal structure of a trapped neddylation intermediate of Cul1^32^ onto our structure, indicates that NEDD8 can be readily accommodated without clashing with Aurora A (Figure 3d). This suggests that Aurora A can engage the WHB domain in a similar manner when bound to active neddylated SCF^fbxw7^ complexes.

### The Myc MB0 segment bridges the Aurora A-Fbxw7 interface and engages Aurora A in a Tpx2-like manner

On the side of Aurora A opposite the WHB domain the relatively flat back surface of Aurora A contacts the convex outer edge of the β-propeller domain of Fbxw7 (Figure 4a). Within the C-lobe of Aurora A, helices αE and αI, as well as the kinase domain C-terminal tail, abut the outermost strands of the 2^nd^ and 3^rd^ blades^33^ of the β-propellor. The curvature of the β-propeller leaves the N-terminal lobe (N-lobe) of Aurora A further from the Fbxw7 surface than the C-lobe, creating a gap on that side of the interface (Figure 4a, all residues of blade 4 of the β-propeller > 10 Å from the Aurora A β2-β3 loop). A notable feature of the SCFMA Cryo-EM density map is the presence of additional tubular density (Figure 4a,b), not accounted for by any elements of Aurora A or Fbxw7, that bridges this gap between Fbxw7 and the N-lobe of Aurora A and is continuous with density that wraps around the N-lobe (Figure 4b). This latter density occupies a pocket termed the Y-pocket^34^ (PIF-pocket in the related AGC kinases^35^) between the regulatory αC-helix and the N-lobe β-sheet that is frequently engaged by Aurora kinase activators^14,36^. Indeed, the shape and location of the additional map density closely resemble the binding mode of Tpx2 (Figure 4c)^14^. It is well established that Tpx2 binding to this pocket allosterically triggers a conformational change of Aurora A to the active state^14,17,18^. It appears that engagement of the Y-pocket of Aurora A within the SCFMA complex triggers an equivalent allosteric switch to the active conformation, enabling the kinase substrate binding cleft to dock onto the WHB domain.

**Figure 4.**
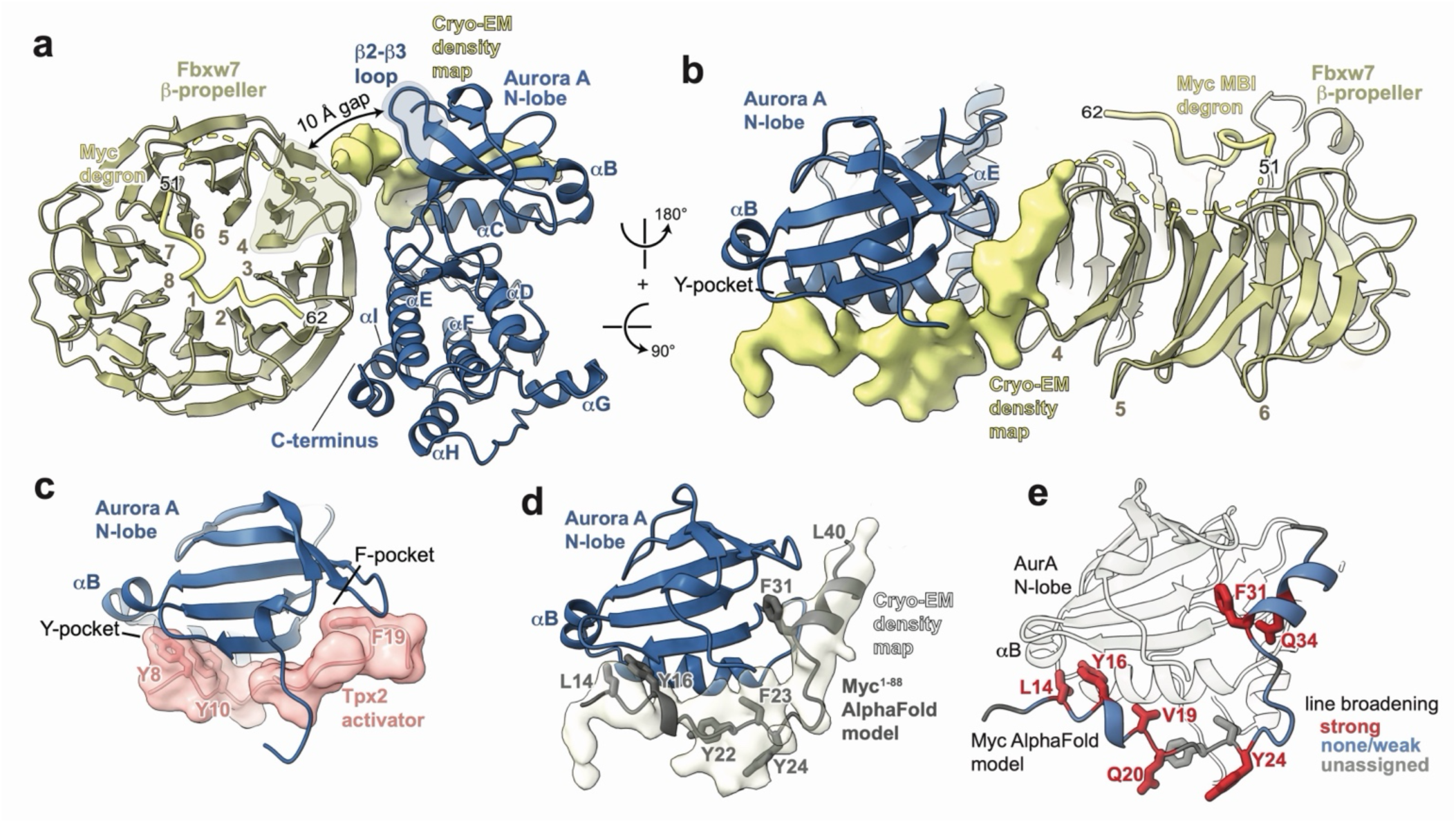
Interaction of Aurora A with the Fbxw7 β-propeller is mediated by a segment of Myc. **a**) The Fbxw7/Aurora A interface is shown with key structural features indicated. The residual Cryo-EM density not accounted for by the molecular model of the structured domains of the complex is shown in yellow. The gap between the 4^th^ blade of the Fbxw7 β-propeller and the β2-β3 loop of Aurora A is highlighted. **b**) A rotated view of the Fbxw7/Aurora A interface is shown. The residual Cryo-EM density not accounted for by the molecular model of the structured domains of the complex is shown in yellow. The Y-pocket and F-pocket interactions are shown, and the Myc MBI degron segment indicated. **c**) The Aurora A/Tpx2 structure (PDB ID: 1OL5) is shown in the same orientation as in panel b, with the Tpx2 surface shown in pink and key residues that engage the Y- and F-pockets of Aurora A highlighted as sticks. **d**) The AlphaFold model of Myc^1-88^ bound to Aurora A, docked into the Cryo-EM density map for the SCFMA structure, is shown in gray in the same orientation as in panels b and c. Residues 13-40 of the MB0 segment from the model are shown in gray with hydrophobic residues predicted to interact with Aurora A shown as sticks. **e**) The Myc AlphaFold model is colored based on the observation of strong (red) or weak (blue) line broadening for the corresponding residues in Joshi et al., 2025, with Aurora A shown in white.

Previous NMR studies on both c-Myc and N-Myc have mapped the residues that bind to Aurora A and shown that the MB0 segment is a major focus of the interaction^22-25^. One end of the tubular density visible in our map is in close proximity to the Myc MBI degron element bound to the Fbxw7 β-propeller and the distance could readily be spanned by the 14-residue linker between MB0 and MBI (Figure 4b). These observations suggest that the additional density corresponds to a portion of Myc MB0 that is bound to Aurora A. An AlphaFold 3 model of the Aurora A/Myc interaction, generated in the absence of the SCF complex and using residues 1-88 of Myc, supported an interaction with MB0 and showed remarkable consistency with the Cryo-EM map (Figure 4d).

Comparison of this model with our previously published NMR data^22^ demonstrated a close correspondence between the Myc MB0 residues predicted to contact Aurora A and those observed to undergo NMR line broadening upon binding Aurora A (Figure 4e). In the model, L14 and Y16 of MB0 engage the Y-pocket of Aurora A, resembling how Y8 and Y10 of Tpx2 contact the kinase^14^. Residues 30-38 of MB0 form an α-helix that fills the tubular density in the Cryo-EM map, bridging the gap between the N-lobe of Aurora A and the β-propeller domain of Fbxw7 (Figure 4a). This helix is locked in place by residue F31 of MB0 which inserts into a hydrophobic pocket (F-Pocket) on the back surface of Aurora A, in a similar manner to how residue F19 of Tpx2 engages Aurora A (Figure 4c)^14^.

### The Myc MB0 segment activates Aurora A kinase activity and is displaced from Aurora A by Tpx2 binding

To test whether the MB0 segment of Myc binds to Aurora A in a manner that resembles the Tpx2 binding mode, we performed a FRET-based competition assay with donor-labeled Aurora A and Myc^1-150^ selectively labeled with acceptor dye at C25 within MB0, using a 43-residue N-terminal segment of Tpx2 shown to be sufficient for nanomolar affinity binding and Aurora A activation^14^. Although Tpx2 led to a dose-dependent reduction in FRET between Aurora A and Myc, even at saturating Tpx2 concentrations approximately 40% of the original FRET efficiency remained (Figure 5a). This indicates that Tpx2 binding causes a local displacement of the MB0 segment containing the labeling site, while Myc remains bound to Aurora A via other interactions, consistent with previous studies of multipartite binding^22-24^. This confirms that Tpx2 specifically interferes with the binding of the MB0 segment of Myc to Aurora A, consistent with the predicted Tpx2-like binding mode.

**Figure 5.**
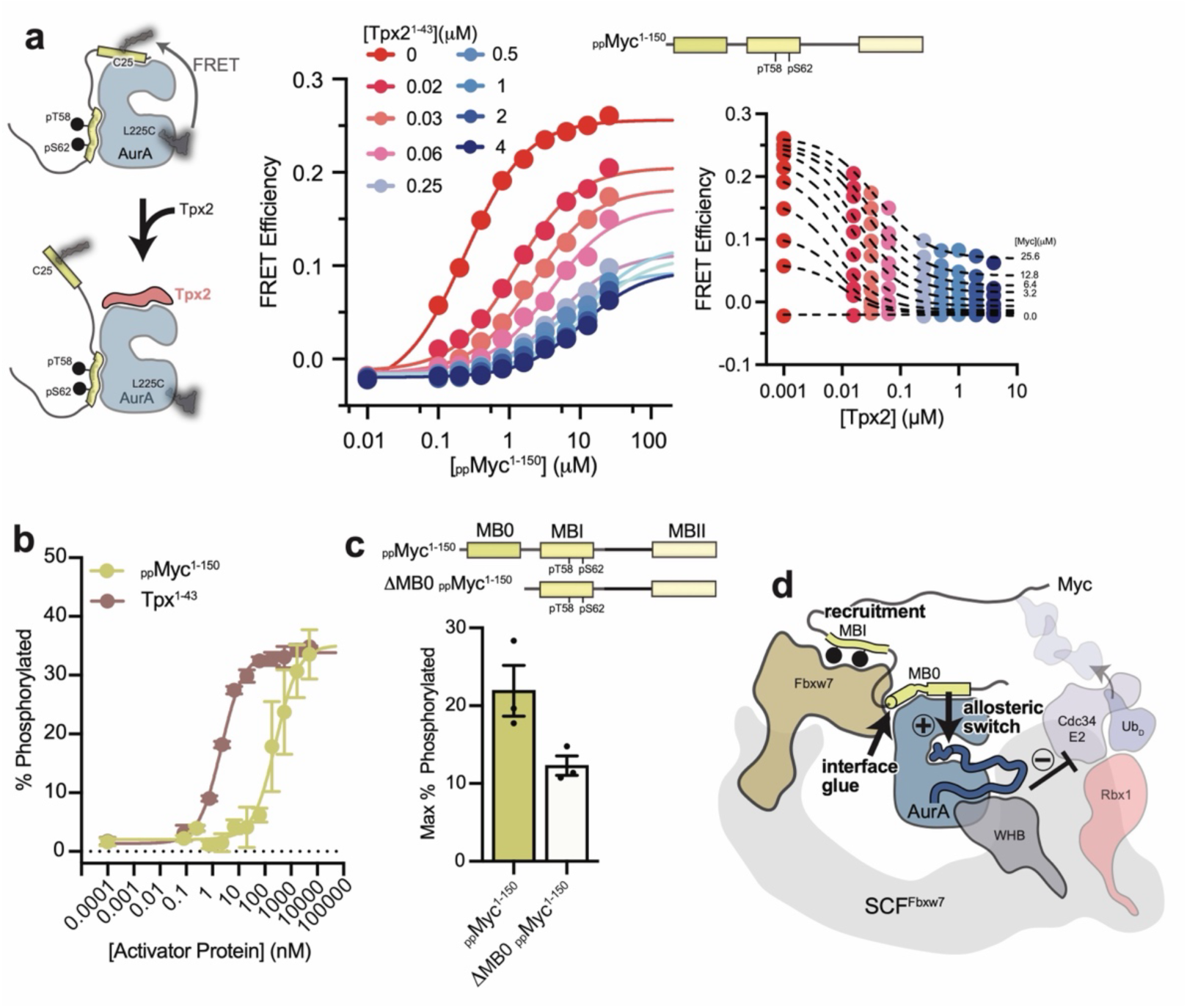
Myc MB0 competes with Tpx2 for binding to Aurora A and activates Aurora A to a similar degree to Tpx2. **a**) Schematic (left) and data (right) for FRET-based competition experiments measuring FRET between A488-labeled Aurora A and Dabcyl-labeled _pp_Myc^1-150^ in the presence of different concentrations of unlabeled Tpx2^1-43^. The FRET data are plotted as a function of Myc concentration in the main panel and were fit to a 1:1 binding model. The inset shows the FRET data plotted as a function of Tpx2 concentration. Data represent mean and s.e.m. ; n = 2 from a single experiment. **b**) Kinase activity assay measuring activation of Aurora A by Tpx2^1-43^ and _pp_Myc^1-150^. Data represent mean ± s.e.m.;n=3 from one of three representative experiments. **c**) Maximal kinase activity at saturating Myc concentrations measured with WT _pp_Myc^1-150^ and with a construct of Myc lacking the MB0 segment (ΔMB0 ppMyc^1-150^). Data represent the fitted saturation points from activation curves, mean ± s.e.m.;n=3. **d**) A schematic model for the mechanism of inhibition of Myc ubiquitination by Aurora A.

Binding of Myc MB0 to Aurora A in a Tpx2-like manner might be expected to activate the kinase. Kinase activity assays performed with Tpx2 and Myc^1-150^ confirmed a similar degree of Aurora A activation by the two activation partners (Figure 5b), consistent with previous reports that N-Myc can activate Aurora A^24,25^. Deletion of the MB0 segment reduced the ability of Myc to activate Aurora A (Figure 5c). These results support a model in which the MB0 element of Myc binds to Aurora A and triggers a conformational switch to the active state, allowing binding to the WHB domain, while simultaneously mediating the interaction of Aurora A with the β-propeller domain of Fbxw7 (Figure 5d).

## Discussion

A substantial body of prior work established that Aurora A plays an important role in regulating the stability of Myc proteins^5,15,16,20,21^. These studies centered on the binding interaction between Aurora A and Myc^22-24^, and drug development efforts have been directed at disrupting this binary complex to restore Myc degradation^20,21^, or alternatively at exploiting it to induce degradation of Myc using proteolysis-targeting chimeras^37^. Nonetheless, several prior observations pointed to Aurora A’s role in a larger macromolecular assembly, including the preferential interaction of Aurora A with T58,S62-phosphorylated Myc in liver cancer cells^16^, and the fact that N-Myc immunoprecipitated from neuroblastoma cells is bound to both Aurora A and Fbxw7^15^. Considering the high affinity of Fbxw7 for the phosphorylated Myc degron^10^ and the high efficiency with which SCF substrate receptors are incorporated into nascent SCF complexes^38^, these observations are consistent with Aurora A being recruited to SCF^fbxw7^ complexes to directly disrupt Myc ubiquitination. Here we have shown that when Aurora A is recruited to the SCF^fbxw7^ complex by Myc it inserts into the core of the ubiquitin ligase complex and forms extensive interactions that lock the relatively dynamic functional domains of the ligase in a single conformation.

A central feature of the Aurora A engagement mechanism is the integral role played by Myc itself in mediating the interaction of Aurora A with the ligase. In the Aurora A/Fbxw7 interface the Myc MB0 element bridges the gap between Fbxw7 and the N-lobe of Aurora A, acting as an adapter to ensure complementarity of the two surfaces. Simultaneously, the binding of Myc MB0 to the Y-pocket of Aurora A triggers a conformational switch of the kinase to the active state, with the resulting extended activation loop permitting engagement of the WHB domain. Thus this widely conserved allosteric switch for regulating kinase catalytic activity has been repurposed to ensure that Aurora A can only engage an SCF^fbxw7^ complex if a Myc substrate is bound, ensuring that the ubiquitination of the numerous other substrates recognized by Fbxw7 is not affected. In turn, the burial of the Aurora A substrate binding cleft by the WHB domain prevents the switch of Aurora A to the active conformation from yielding kinase activity within the SCFMA complex.

In cells, SCF complexes perform substrate ubiquitination in a tightly regulated lifecycle^39^. Substrate-bound F-box/Skp1 receptor modules are assembled with Cul1/Rbx1 modules to form intact SCF complexes in a process accelerated by the exchange factor CAND1^38^. Nascent SCF complexes are neddylated by the NEDD8-specific E2 enzyme Ube2M, resulting in SCF activation and initiation of substrate priming and polyubiquitination. The cycle is completed when dissociation of ubiquitinated substrates triggers deneddylation by the COP9 signalosome, allowing CAND1 to promote recycling of F-box/Skp1 modules. Engagement of Aurora A into the core of an assembled SCF^fbxw7^ complex could interfere with several of these steps. By locking the WHB domain in a single conformation, Aurora A engagement would interfere with the nanometer-scale movements of the WHB domain necessary for positioning the priming E2 for ubiquitin transfer^26,40^. By enforcing a rotated conformation of the Fbxw7 β-propeller domain Aurora A may also promote SCF disassembly, returning Myc-bound Fbxw7/Skp1 subcomplexes to the cellular pool of substrate-bound F-box/Skp1 complexes awaiting ubiquitination. Such a mechanism could allow for disassembly of active neddylated SCF complexes, which are immune to the activity of CAND1. If this is the case, the Aurora A mechanism could represent a novel route for achieving substrate-selective manipulation of the SCF life cycle.

Our structure provides an answer to the longstanding question of why certain Aurora A inhibitors promote Myc degradation while most have no effect. Like many kinase inhibitors, these ATP-competitive inhibitors bind in the active site of Aurora A and can interact with the catalytic DFG motif and stabilize it in either the active conformation (DFG-in) or various inactive conformations (DFG-out, DFG-inter)^41^. Because the activation loop follows the DFG motif in the primary sequence, inhibitor-induced conformational changes of the DFG motif can be coupled to conformational changes of the activation loop. However, with some inhibitors like VX-680, induction of the DFG-out state is coupled to changes in only the proximal N-terminal end of the activation loop, and does not propagate to the distal C-terminal end, where the WHB domain impinges on Aurora A. Only inactive-state inhibitors that trigger wholesale conformational changes of the activation loop, including in particular it’s C-terminal end, like MLN8237 and CD532, can destabilize the WHB interaction and promote Aurora A dissociation. Because the N-lobe of Aurora A is glued to Fbxw7 by the Myc MB0 segment, inhibitors that induce an opening of the active site and concomitant movement of the N-lobe might also weaken Aurora A engagement. We anticipate that an optimal allosteric modulator would combine multiple features in a single molecule, including weakening of Myc binding to the Y-pocket to reduce Aurora A recruitment and prevent the allosteric switch to the active state, disruption of the F-pocket interaction via active site opening or other means, and the rearrangement of the Aurora A activation loop and substrate binding cleft to block the WHB domain interaction. Our structure provides the necessary structural framework for the design of such inhibitors.

## Methods

### Protein expression and purification

#### Cul1:Rbx1

Human Cullin1 (residues 13-776, Δ58-81) was co-expressed with human Rbx1 (residues 16-108) in OverExpress C43(DE3) *E.coli* for 16 h at 18 °C in LB. Both proteins contained N-terminal hexa-histidine tags (His-tags) and TEV protease sites. Cell pellets were resuspended in lysis buffer (20 mM Tris-HCl pH 8.0, 30 mM imidazole, 500 mM NaCl, 5% (v/v) glycerol, and 1 mM TCEP), supplemented with nuclease (New England Biolabs), and lysed by sonication. Lysates were clarified by centrifugation and loaded onto a 5 mL HisTrap FF column (Cytiva) equilibrated with lysis buffer. The column was washed with 10 column volumes (CV) of lysis buffer, followed by elution with 5 CV of elution buffer (20 mM Tris-HCl pH 8.0, 500 mM imidazole, 500 mM NaCl, 5% (v/v) glycerol, and 1 mM TCEP). Protein was buffer exchanged using a HiPrep 26/10 desalting column (Cytiva) into ion-exchange chromatography (IEX) buffer A (20 mM Tris-HCl pH, 30 mM NaCl, and 5% (v/v) glycerol). Protein was digested with TEV protease overnight at 4 °C, loaded onto a 5 mL HiTrap Q HP anion exchange column (Cytiva) equilibrated with IEX buffer A, and eluted with a linear gradient from 0% to 50% IEX buffer B (20 mM Tris-HCl, pH 8.0, 1 M NaCl, and 5% (v/v) glycerol) over 20 CV. Fractions containing the Cul1:Rbx1 complex were identified by SDS-PAGE and concentrated using a 10 kDa MWCO centrifugal filter. The sample was further purified by size exclusion chromatography using a HiLoad 16/600 Superdex 200 pg column (Cytiva) in size exclusion buffer (25 mM HEPES pH 7.5, 150 mM NaCl, 5% (v/v) glycerol, and 1 mM TCEP).

#### Fbxw7:Skp1

Human Fbxw7 (residues 263–707) and human Skp1 (residues 1-163, Δ37-42, and GGSG replacing Δ70-81) were co-expressed in *E.coli* BL21(DE3) cells for 18 h at 16 °C in LB. The Fbxw7 construct contained a N-terminal His- and Venus-tags followed by a TEV cleavage site, while the Skp1 construct contained an N-terminal His-tag with a TEV cleavage site. Cell pellets were resuspended in lysis buffer (20 mM Tris-HCl pH 8.0, 500 mM NaCl, 20 mM imidazole, 5% (v/v) glycerol, and 1 mM TCEP), supplemented with nuclease and lysed by sonication. Lysates were clarified and loaded onto a 5 mL HisTrap FF affinity column (Cytiva) pre-equilibrated with lysis buffer and the column was washed with 10 CV of lysis buffer. Fbxw7:Skp1 was eluted using elution buffer (20 mM Tris-HCl pH 8.0, 500 mM NaCl, 500 mM imidazole, 5% (v/v) glycerol, and 1 mM TCEP) and buffer-exchanged into lysis buffer using a HiPrep 26/10 desalting column (Cytiva). Tags were removed from the sample with TEV protease overnight at 4 °C. The cleaved sample was loaded onto a 5 mL HisTrap FF affinity chromatography column (Cytiva) equilibrated with lysis buffer to separate the cleaved Fbxw7:Skp1 complex from the cleaved tags and TEV protease. The sample was buffer exchanged using a HiPrep 26/10 desalting column (Cytiva) equilibrated into IEX buffer A (20 mM Tris-HCl pH 7.6, 50 mM NaCl, 5% (v/v) glycerol, and 1 mM TCEP). The sample was then loaded onto an equilibrated 5 mL HiTrap Q HP anion exchange column and eluted using a linear gradient from 0% to 50% IEX buffer B (20 mM Tris-HCl, pH 7.6, 1 M NaCl, 5% (v/v) glycerol, and 1 mM TCEP). The Fbxw7:Skp1 complex was further purified by size exclusion chromatography using a HiLoad 16/600 Superdex 200 pg column (Cytiva) in size exclusion buffer (25 mM HEPES pH 7.5, 150 mM NaCl, 5% (v/v) glycerol, and 1 mM TCEP).

#### Aurora A

Human Aurora kinase A kinase domain (residues 122–403) containing C290A and C383S mutations and a TEV-cleavable N-terminal His-tag was expressed in *E.coli* BL21(DE3)-RIL cells overnight at 18 °C in TB and purified and labeled as previously described^22,42^. For fluorophore labeling, a L225C mutation was incorporated using the QuickChange Lightning Mutagenesis Kit (Agilent).

#### Myc

Human Myc (residues 1-88, 1–150, and 1-331) containing a non-cleavable N-terminal His-tag was expressed in *E.coli* BL21(DE3) overnight at 37 °C and purified as described previously^22^. Mutagenesis to prepare constructs with single cysteine residues was performed using site-directed mutagenesis. Purified Myc constructs were stored in size exclusion buffer (25 mM HEPES pH 7.5, 150 mM NaCl, 5% (v/v) glycerol, and 1 mM TCEP).

#### N-Myc

Human N-Myc (residues 1-137) with an N-terminal TEV-cleavable His-tag and NusA solubility tag was expressed in *E.coli* BL21(DE3)-RIL cells overnight in LB media to at 20° C. This construct was purified as described previously^23^.

#### CDK2/CyclinA

Human CDK2 (residues 1-298) with an N-terminal TEV-cleavable His-tag and bovine CyclinA2 (residues 171–432) with a non-cleavable C-terminal His-tag were expressed and purified as described previously^43^.

#### GSK3β

Human GSK3β (res. 26-383) with a TEV-cleavable His-tag was expressed in *E.coli* BL21(DE3)-RIL cells overnight in TB media to at 18° C. Cell pellets were resuspended in lysis buffer (20 mM Tris pH 7.5, 300 mM NaCl, 5% (v/v) glycerol) and lysed via sonication. Lysates were clarified by centrifugation and loaded onto a pre-equilibrated 5 mL HisTrap FF column (Cytiva). Column was washed with wash buffer (20 mM Tris pH 7.5, 300 mM NaCl, 45 mM imidazole, 5% (v/v) glycerol) and protein was eluted with elution buffer (20 mM Tris pH 7.5, 300 mM NaCl, 250 mM imidazole, 5% (v/v) glycerol).

#### AppBP1:Uba3 and Ube2M

The human E1 dimer of AppBP1 (residues 1-534) and Uba3 (residues 22-463), as well as human Ube2M (residues 2-183) vectors were used for *in vitro* neddylation of Cul1. AppBP1 contained a non-cleavable His-tag and Ube2M contained an N-terminal HRV-3c-cleavable glutathione S-transferase (GST) tag. The AppBP1/Uba3 E1 dimer and Ube2M were expressed and purified as described previously^44^.

#### Nedd8

Human Nedd8 (residues 1-76) with an N-terminal HRV-3c cleavable GST tag was expressed in *E.coli* BL21(DE3)-RIL cells for 18 h at 16 °C in LB. Cells were resuspended in lysis buffer (20 mM Tris-HCl pH 8.0, 500 mM NaCl, 5% (v/v) glycerol, and 1 mM TCEP), supplemented with nuclease, and lysed by sonication. Cell lysates were clarified by centrifugation and loaded onto a 5 mL GSTrap affinity column (Cytiva) equilibrated with lysis buffer. The column was washed with 30 CV of lysis buffer, followed by elution with 10 CV of elution buffer (20 mM Tris-HCl pH 8.0, 500 mM NaCl, 10 mM glutathione, 5% (v/v) glycerol, and 1 mM TCEP). HRV-3C protease (Millipore Sigma) was added and the sample dialyzed overnight at 4 °C against buffer containing 25 mM HEPES, pH 7.5, 150 mM NaCl, 5% (v/v) glycerol, and 1 mM TCEP. Nedd8 was further purified by size exclusion chromatography using a HiLoad 16/600 Superdex 75 pg column (Cytiva) in size exclusion buffer (25 mM HEPES pH 7.5, 150 mM NaCl, 5% (v/v) glycerol, and 1 mM TCEP).

#### UbcH5a

Human UbcH5a (residues 1-147) (Addgene #61081) was expressed in *E.coli* BL21(DE3)-RIL cells 18 h in TB at 16 °C. This construct contains an N-terminal His-tag and SUMO solubility tag that is cleaved using SenpI (Biotechne). Cells were resuspended in lysis buffer (50 mM Tris-HCl pH 8.0, 500 mM NaCl, 40 mM imidazole, 10% (v/v) glycerol), supplemented with nuclease, and lysed by sonication. Cell lysates were clarified by centrifugation and loaded onto a 5 mL HisTrap FF column (Cytiva) equilibrated with lysis buffer. The column was washed with 10 CV of lysis buffer and protein was eluted with elution buffer (50 mM Tris pH 8.0, 500 mM NaCl, 500 mM imidazole, 10% (v/v) glycerol). SenpI was added to eluted protein and was dialyzed overnight at 4 °C against lysis buffer. The sample was subsequently loaded onto the same 5 mL HisTrap FF affinity chromatography column (Cytiva) and the flowthrough collected. Cleaved UbcH5a was further purified by size exclusion chromatography using a HiLoad 16/600 Superdex 75 pg column (Cytiva) in size exclusion buffer (25 mM HEPES pH 7.5, 150 mM NaCl, 5% (v/v) glycerol, and 1 mM TCEP).

#### Cdc34a

Human Cdc34a (residues 2-236) with an N-terminal TEV cleavable GST tag was expressed in *E.coli* BL21(DE3)-RIL cells overnight in LB at 16 °C. Cells were resuspended in lysis buffer (20 mM Tris-HCl pH 8.0, 500 mM NaCl, 5% (v/v) glycerol, and 1 mM TCEP), supplemented with nuclease, and lysed by sonication. Cell lysates were clarified by centrifugation and loaded onto a 5 mL GSTrap affinity column (Cytiva) pre-equilibrated with lysis buffer. The column was washed with 30 CV of lysis buffer, followed by elution with 10 CV of elution buffer (20 mM Tris-HCl pH 8.0, 500 mM NaCl, 10 mM glutathione, 5% (v/v) glycerol, and 1 mM TCEP).

TEV protease was added to the eluted protein was dialyzed overnight at 4 °C against buffer containing 25 mM HEPES, pH 7.5, 150 mM NaCl, 5% (v/v) glycerol, and 1 mM TCEP. Cleaved Cdc34a was further purified by size exclusion chromatography using a HiLoad 16/600 Superdex 75 pg column (Cytiva) in size exclusion buffer (25 mM HEPES pH 7.5, 150 mM NaCl, 5% (v/v) glycerol, and 1 mM TCEP).

#### Ubiquitin

Human ubiquitin (residues 1-76) was expressed without any affinity tags in *E.coli* BL21(DE3) cells overnight in LB at 18 °C. Cells were resuspended in lysis buffer (25 mM sodium acetate pH 7.0, 10 mM BME, 10% (v/v) glycerol), mixed with one c0mplete ULTRA protease inhibitor tablet (Roche) and lysed by sonication. Cell lysate was placed in boiling hot water for 7-10 min followed by pH adjustment to 4.5 using glacial acetic acid. After sonication, boiling, and pHing, the lysate was then clarified using centrifugation and loaded onto a 5 mL HiTrap SP Sepharose column (Cytiva) pre-equilibrated with IEX buffer A (25 mM NaCl, pH 4.5) and eluted using a linear gradient of IEX buffer B (500 mM NaCl, pH 4.5). Ubiquitin was further purified by size exclusion chromatography using a HiLoad 16/600 Superdex 75 pg column (Cytiva) in size exclusion buffer (50 mM Tris pH 8.0, 50 mM NaCl, 5% (v/v) glycerol, and 1 mM TCEP).

#### In vitro phosphorylation of Myc proteins

Purified human Myc was phosphorylated *in vitro* using pCDK2, cyclin A, GSK3β^45^. Phosphorylation reactions contained 20 µM Myc, 20 nM pCDK2, 20 nM cyclin A, and 50 nM GSK3β in phosphorylation buffer consisting of 25 mM HEPES (pH 7.0), 100 mM NaCl, 50 mM MgCl₂, 5% (v/v) glycerol, and 1 mM TCEP. Reactions were initiated by the addition of 500 µM ATP and incubated for 1 h at room temperature. Following incubation, reactions were buffer exchanged into 25 mM HEPES (pH 7.5), 150 mM NaCl, 5% (v/v) glycerol, and 1 mM TCEP. Phosphorylation was assessed by Phos-tag SDS-PAGE (Fujifilm) and intact protein LC-MS.

#### Neddylation of Cul1

Purified Cul1:Rbx1 (10 μM) was completed in ubiquitination buffer (50 mM Tris, pH 7.0, 50 mM NaCl, 10 mM MgCl_2_, 1 mM TCEP) with 100 nM AppBP1:Uba3, 25 nM Ube2M, 15 μM Nedd8, and 1 mM ATP. Reactions were monitored at 30 min intervals by protein band shifts on SDS-PAGE to determine neddylation efficiency. Once neddylation was determined complete the reaction mixture was desalted into Cul1:Rbx1 IEX buffer A (20 mM Tris-HCl pH, 30 mM NaCl, and 5% (v/v) glycerol) to quench the reaction and remove ATP. Cul1_Nedd8_:Rbx1 was then purified from the neddylation reaction components by IEX and size exclusion chromatography as described for the Cul1:Rbx1 purification protocol.

#### Myc Ubiquitination

Ubiquitination reactions were performed in ubiquitination buffer (50 mM Tris, pH 7.0, 50 mM NaCl, 10 mM MgCl_2_, 1 mM TCEP) with 1 μM Myc (alexa-488 labeled on C70) substrate, 100 nM Ube1 (BioTechne), 300 nM UbcH5a, 300 nM Cdc34a, 30 μM ubiquitin, 240 nM Cul1_Nedd8_:Rbx1, 1 μM Fbxw7:Skp1, 0-10 μM Aurora A and 1-10 mM ATP. Reactions were initiated using Cul1_Nedd8_:Rbx1 or ATP and were quenched using SDS-PAGE loading dye at various time points. Ubiquitination was assessed using SDS-PAGE and gels were imaged using a ChemiDoc Imager (Bio-Rad) on the Blot, 488 setting with a 5 s exposure time.

### Cryo-EM structure determination

#### Cryo-EM sample preparation

Purified Cul1:Rbx1 and Fbxw7:Skp1 were combined at 20 µM final concentration of each protein in 25 mM HEPES pH 7.5 at 4 °C, 150 mM NaCl, 5% (v/v) glycerol, and 1 mM TCEP. The mixture was incubated on ice for 15 min. Doubly phosphorylated Myc^1-150^ was added to a final concentration of 30 µM, followed by Aurora kinase A at a final concentration of 20 µM. The sample was incubated on ice for an additional 1 hour and then subjected to size-exclusion chromatography using a Superdex 200 Increase 10/300 GL equilibrated in 25 mM HEPES pH 7.5 at 4 °C, 150 mM NaCl, 5% (v/v) glycerol, and 1 mM TCEP. Fractions containing the SCF^fbxw7^ complex and co-eluting Aurora A were identified by SDS-PAGE. Protein concentrations were estimated by measuring absorbance at 280 nm assuming full occupancy of all subunits in the SCFMA complex. Selected fractions were diluted to a final SCFMA complex concentration of 1 µM in SEC buffer supplemented with 0.3 mM CHAPSO and additional Aurora A to a final concentration of 10 µM. Samples were incubated on ice for 1 hour before vitrification. Quantifoil R 2/1 300-mesh copper grids were glow-discharged for 30 s using a PELCO glow discharge system. For all samples, 3 µL was applied to the grids and vitrified by plunge-freezing into liquid ethane using a Vitrobot Mark IV (Thermo Fisher Scientific) maintained at 4 °C and 95% relative humidity.

#### Cryo-EM data collection

Cryo-EM data were collected at the Vanderbilt Center for Structural Biology Cryo-EM Facility and the University of Minnesota Characterization Facility. Data collected at Vanderbilt University were acquired using a Titan Krios TEM (Thermo Fisher Scientific) operating at 300 kV and equipped with a Gatan K3 direct electron detector and a GIF energy filter with a slit width of 10 eV. Movies were acquired using EPU (Thermo Fisher Scientific) at a nominal magnification of 105,000×, corresponding to a calibrated pixel size of 0.824 Å/pixel. Images were collected over a defocus range of −0.8 to −2.2 µm, with a total electron exposure of 51.5 e⁻/Å² fractionated into 50 frames over 1.4 s. A total of 55,673 micrographs were acquired. Data collected at the University of Minnesota were acquired using a Thermo Fisher Glacios 2 TEM operating at 200 kV and equipped with a Falcon 4i direct electron detector and a Selectris energy filter with a slit width of 10 eV. For the SCFMA dataset data were acquired during two separate imaging sessions on the same grid and subsequently merged. Movies were collected at a pixel size of 0.69 Å/pixel, with a total electron exposure of approximately 47.8 e⁻/Å² fractionated into 114 frames over 3.35 s. Images were acquired using a defocus range of −0.8 to −2.0 µm. A total of 10,016 and 9,992 micrographs were collected during the first and second acquisition sessions, respectively, yielding 20,008 micrographs.

#### Cryo-EM data processing

Cryo-EM data were processed using CryoSPARC v5.0.6. Movies were subjected to patch motion correction and patch contrast transfer function (CTF) estimation followed by micrograph curation. For the SCFM structure (see Figure S2), a total of 55,678 micrographs were retained for subsequent processing. An initial round of blob-based particle picking on a subset of the data followed by 2D and 3D classification was used to generate initial SCFM volumes for template generation. Template based particle picking was performed on the full dataset using 18 reference templates and a particle diameter of 220 Å. Particle picks were filtered based on normalized cross correlation and local power scores and extracted particles Fourier-cropped from 432 to 216 pixels for initial processing. Following 2D classification, 3,471,527 particles were selected for ab initio reconstruction and heterogeneous refinement into eight classes. Two classes representing the SCFM complex were combined and the particles re-extracted without Fourier cropping at a pixel size of 0.824 Å/pixel and combined for further NU-refinement without imposed symmetry (C1). The final consensus reconstruction contained 1,914,385 particles and achieved a global resolution of 3.03 Å, as determined by the gold-standard Fourier shell correlation (FSC) criterion of 0.143. Because the Fbxw7 β-propeller and Myc MBI segment were not well resolved in the consensus map, local refinement with particle subtraction was used to improve this region, with a local refinement mask centered on the β-propeller domain and bound Myc (see Figure S9). In the resulting improved map, the Myc MBI degron segment could be readily identified (Figure S9) adopting a similar conformation to that seen in the SCFMA structure, described below.

For the SCFMA structure two datasets containing 10,016 and 9,992 movies were processed independently (see Figure S3). Following particle picking, particles were extracted using a 512-pixel box and Fourier cropped to 256 pixels for initial processing. Multiple rounds of 2D classification yielded 928,617 and 538,993 particles from datasets 1 and 2, respectively. Selected particles were subjected to ab initio reconstruction, heterogeneous refinement, and 3D classification to enrich particle populations representing the SCFMA complex. Particles from each dataset were independently subjected to nonuniform (NU) refinement, with additional global CTF refinement performed on dataset 1. Following particle re-extraction at the original pixel size of 0.69 Å/pixel and further NU-refinement, reconstructions containing 35,174 and 47,741 particles were obtained at resolutions of 4.41 and 5.81 Å, respectively. Particles from both datasets were subsequently combined and subjected to NU-refinement without imposed symmetry (C1). A final round of ab initio refinement and heterogeneous refinement was performed to further enrich the particle set for SCFMA complexes, followed by a final round of NU-refinement. The final consensus reconstruction contained 40,745 particles and achieved a global resolution of 4.12 Å, as determined by the gold-standard Fourier shell correlation (FSC) criterion of 0.143.

#### Model building and refinement

An initial SCFM model was built into the SCFM density map using rigid body docking of the individual domains from the previously determined structures of Cul1/Rbx1 (6TTU)^26^ and Fbxw7/Skp1/Myc (7T1Z)^10^. This initial model was subjected to a round of model building in Coot^46^ and real space refinement in Phenix^47^. The resulting model yielded excellent correlation with the map in well resolved regions, with Q-score values in the N-terminal Cul1 core and Fbxw7 F-box domain of 0.6-0.8, and lower values in the less well resolved regions, including the Cul1 CTD/Rbx1 and the β-propeller of Fbxw7 and Myc (0.4-0.6), consistent with these structural elements adopting multiple conformations (Figure S5).

An initial SCFMA model was built using the refined SCFM model for the Skp1 and Cul1 subunits and F-box domain of Fbxw7, the previously determined structure of Fbxw7/Myc^10^ to model the Fbxw7 β-propeller and Myc MBI degron segment, and the Aurora A kinase domain from the structure of Aurora A bound to Tpx2 (1OL5). These elements were positioned by rigid body docking into the SCFMA map, followed by manual model building in Coot^46^ and real space refinement in Phenix^47^ (Figure S6).

#### Kinase Activity Assays

Kinase activities of Aurora A mixed with Myc or Tpx2 were determined using the Z’-Lyte kinase assay kit (Thermo Fisher, Ser/Thr peptide 1). Briefly, protein samples were purified over size exclusion chromatography into Activity Assay Buffer (25 mM HEPES pH 7.5, 150 mM NaCl, 10 mM MgCl_2_) supplemented with 0.02% Tween-20 and 0.1 mg/ml of bovine gamma globulin (Sigma). Reactions were run at 5 nM Aurora A and 500 μM ATP in 384-well plates scanned with a fluorescence plate reader using Magellan Standard software (Tecan) at 25°C. The peptide utilized is related to the porcine pyruvate liver kinase peptide (LRRASLG, kemptide), with a final concentration of 2 μM. Ratiometric FRET values were converted into %phosphorylated using phosphorylated and unphosphorylated standards according to the Z’-Lyte kit protocol and fit using Prism 10 (GraphPad).

#### Time-resolved fluorescence

Intermolecular FRET between Aurora A and Myc was measured using an L225C mutant of Aurora A and phosphorylated constructs of Myc with a single cysteine at C25. For Fbxw7 competition experiments, 50 nM Alexa 488-labeled Myc^1-331^ (donor) was used with different concentrations of Dabcyl-labeled Aurora A (acceptor), whereas for Tpx2 competition experiments 50 nM Alexa 488-labeled Aurora A (donor) was used with different concentrations of Dabcyl-labeled Myc^1-150^ (acceptor). Serially diluted unlabeled Tpx2 or Fbxw7 were mixed with labeled Aurora A and Myc. Unlabeled Myc and Aurora A were used for donor-only controls in Tpx2 and Fbxw7 competition experiments, respectively. Experiments were performed in 384-well black bottom plates (Costar). Plates were incubated at room temperature for 1 hour to reach equilibrium before initiating fluorescence lifetime measurements performed with a custom-built fluorescence lifetime plate reader (Photonic Pharma)^48^. Lifetime values were determined by a fitting procedure in MATLAB and Python in which individual fluorescence decays were modeled as a convolution of an exponential decay with the experimentally determined instrument response function. Lifetime values were plotted in GraphPad Prism and used to calculate average FRET efficiency and *K_D_* values.

#### AlphaFold 3 modeling

Modeling of the interaction between Aurora A and Myc was performed using the AlphaFold 3 server^49^ as in our previous work^22^, but using only the first 88 residues of Myc. Residues T58 and S62 of Myc^1-88^ and residue T288 of Aurora A^122-403^ were modeled in the phosphorylated state. In two independent modeling runs four of the five models generated showed a similar binding mode of the Myc MB0 segment to the N-lobe of Aurora A. A representative model is shown in Figure 4d.

## Acknowledgements

We thank Ryan Abdella, Scott Collier and Melissa Chambers for assistance with Cryo-EM data collection, and Ning Zheng, Brenda Schulman, Chittaranjan Das, William Weis, and Gary Kleiger for providing expression constructs. We also thank Ning Zheng and Brenda Schulman for helpful discussions. N.M.L. is supported by NIH grants R01CA244645 and R01CA255513, J.C.J. by ACS grant PF-25-1509730-01-PFMBB and K.M.D. by K99GM157491. D.A.T. received support from the NIH Chemistry-Biology Interface Training Grant 5T32GM132029-6. This work was supported in part by NIH P30 CA77598 through the Masonic Cancer Center Analytical Biochemistry & Mass Spectrometry Facility and Yingchun Zhao.

## Author Contributions

K.M.D. initiated project, conceived and designed experiments and helped write the manuscript, J.C.J. performed electron microscopy experiments and data analysis and helped write the manuscript, K.M.B. assisted with sample preparation and performed FRET experiments, L.P.F. performed kinase activity assays, M.F.G. assisted with FRET experiments, D.A.T. assisted with sample preparation, N.J. performed AlphaFold modeling and interpretation of NMR data, R.B. assisted with project design and with data analysis and interpretation, M.J.S. supervised Cryo-EM experiments, supervised and performed Cryo-EM data analysis and helped write the manuscript and N.M.L. supervised the project, conceived and designed experiments, assisted with Cryo-EM data processing and wrote the manuscript.

