## Supplemental Figures and Table for "A druggable allosteric switch in Aurora kinase A controls ubiquitination of Myc by the SCF^fbxw7^ ubiquitin ligase"

[#]Corresponding author: nml@umn.edu

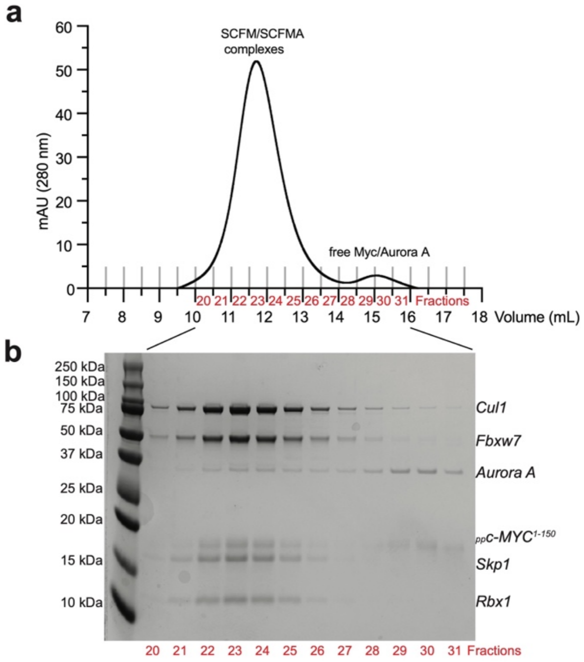

**Figure S1. Purification of SCFM and SCFMA complexes by size exclusion chromatography. a**) Size exclusion chromatogram for SCFMA sample with SCFM/SCFMA complexes and free Myc/Aurora A subcomplexes indicated. The fractions collected for SDS-PAGE are highlighted in red. **b**) SDS-PAGE analysis of fractions from size exclusion chromatography. The individual proteins are indicated on the right and the fractions from the size exclusion chromatography are highlighted in red.

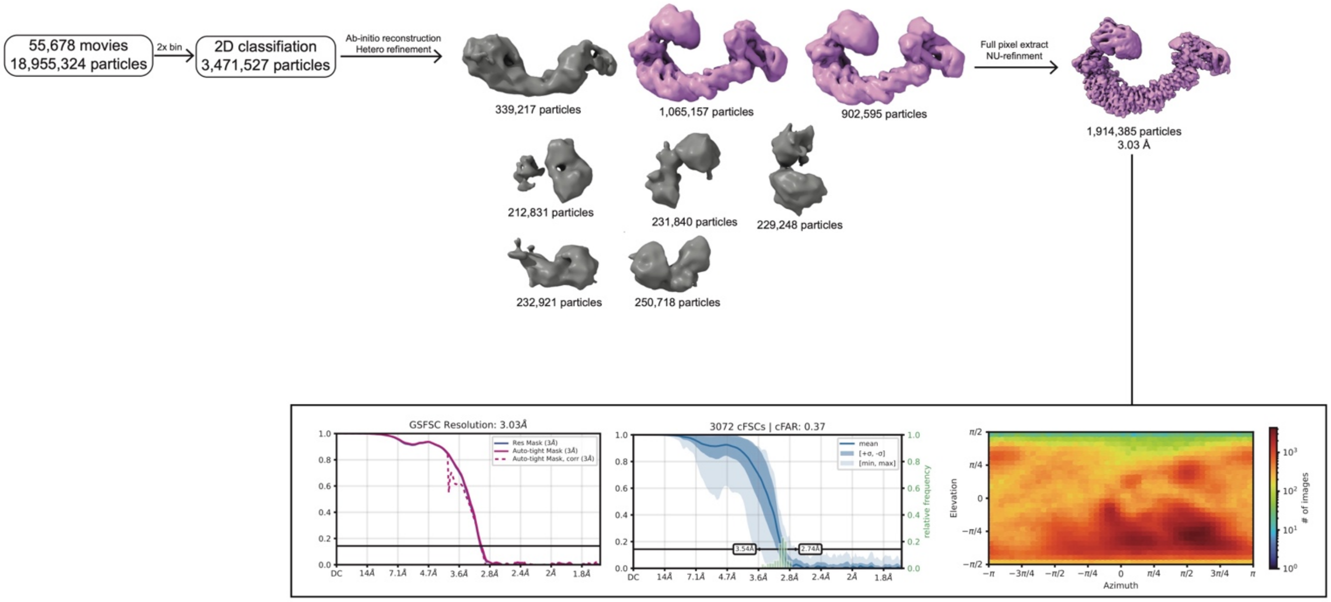

**Figure S2. Data processing pipeline for the SCFM structure.** A schematic of the processing workflow is shown for the SCFM structure. Particle stacks selected for further processing after Ab initio reconstruction and heterogeneous refinement/3D classification are shown in purple . The insets show the resolution estimation based on gold standard Fourier shell correlation (left), the conical FSC (middle) and the particle orientation distributions (right).

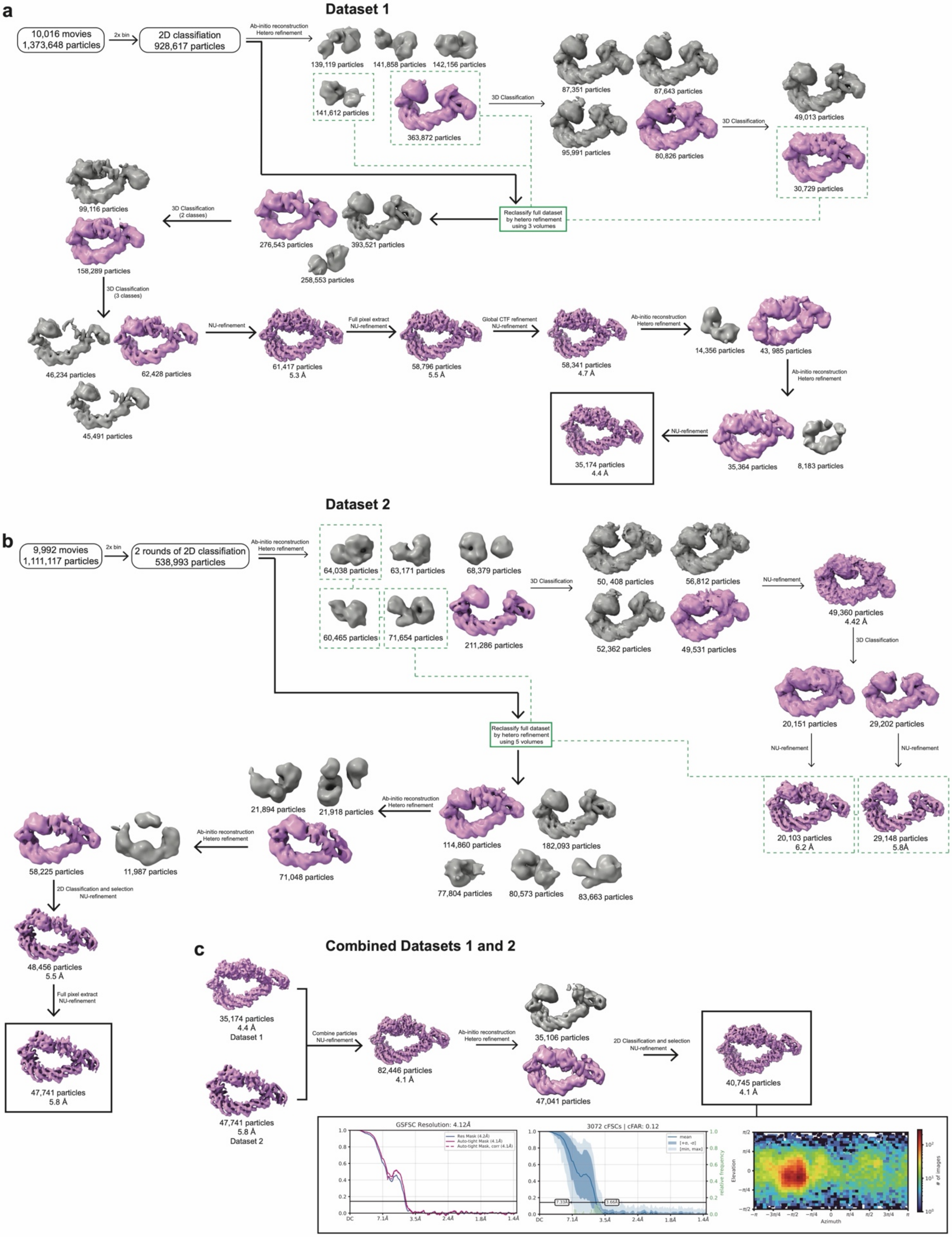

a
Dataset 1
10,016 movies
1,373,648 particles
2x bin
2D classifiation
928,617 particles
Ab-initio reconstruction
Hetero refinement
139,119 particles
141,858 particles
142,156 particles
141,612 particles
363,872 particles
3D Classification
87,351 particles
87,643 particles
95,991 particles
80,826 particles
3D Classification
49,013 particles
30,729 particles
Reclassify full dataset
by hetero refinement
using 3 volumes
276,543 particles
393,521 particles
258,553 particles
3D Classification
(2 classes)
99,116 particles
158,289 particles
3D Classification
(3 classes)
46,234 particles
62,428 particles
45,491 particles
NU-refinement
61,417 particles
5.3 Å
Full pixel extract
NU-refinement
58,796 particles
5.5 Å
Global CTF refinement
NU-refinement
58,341 particles
4.7 Å
Ab-initio reconstruction
Hetero refinement
14,356 particles
43, 985 particles
Ab-initio reconstruction
Hetero refinement
35,364 particles
8,183 particles
NU-refinement
35,174 particles
4.4 Å
b
Dataset 2
9,992 movies
1,111,117 particles
2x bin
2 rounds of 2D classifiation
538,993 particles
Ab-initio reconstruction
Hetero refinement
64,038 particles
63,171 particles
68,379 particles
60,465 particles
71,654 particles
211,286 particles
3D Classification
50, 408 particles
56,812 particles
52,362 particles
49,531 particles
NU-refinement
49,360 particles
4.42 Å
3D Classification
20,151 particles
29,202 particles
NU-refinement
NU-refinement
20,103 particles
6.2 Å
29,148 particles
5.8Å
Reclassify full dataset
by hetero refinement
using 5 volumes
114,860 particles
182,093 particles
77,804 particles
80,573 particles
83,663 particles
Ab-initio reconstruction
Hetero refinement
21,894 particles
21,918 particles
71,048 particles
Ab-initio reconstruction
Hetero refinement
58,225 particles
11,987 particles
2D Classification and selection
NU-refinement
48,456 particles
5.5 Å
Full pixel extract
NU-refinement
47,741 particles
5.8 Å
c
Combined Datasets 1 and 2
35,174 particles
4.4 Å
Dataset 1
47,741 particles
5.8 Å
Dataset 2
Combine particles
NU-refinement
82,446 particles
4.1 Å
Ab-initio reconstruction
Hetero refinement
35,106 particles
47,041 particles
2D Classification and selection
NU-refinement
40,745 particles
4.1 Å
GSFSC Resolution: 4.12Å
Res Mask (4.2Å)
Auto-tight Mask (4.1Å)
Auto-tight Mask, corr (4.1Å)
1.0 0.8 0.6 0.4 0.2 0.0
DC 7.1Å 3.5Å 2.4Å 1.8Å 1.4Å
3072 cFSCs | cFAR: 0.12
mean
[+σ, -σ]
[min, max]
1.0 0.8 0.6 0.4 0.2 0.0
7.33Å
3.66Å
DC 7.1Å 3.5Å 2.4Å 1.8Å 1.4Å
1.0 0.8 0.6 0.4 0.2 0.0
relative frequency
Elevation
$\pi/2$ $\pi/4$ $0$ $-\pi/4$ $-\pi/2$
$-\pi$ $-3\pi/4$ $-\pi/2$ $-\pi/4$ $0$ $\pi/4$ $\pi/2$ $3\pi/4$ $\pi$
Azimuth
$10^2$ $10^1$ $10^0$
# of images

**Figure S3. Data processing pipeline for the SCFMA structure. a-c**) Schematics of the processing workflow are shown for the SCFMA structure. Datasets 1 and 2 (panels **a** and **b**, respectively) were processed separately and then combined (panel **c**) to generate the final refined map of the SCFMA structure. Particle stacks selected for further processing after Ab-initio reconstruction and heterogeneous refinement or 3D classification are shown in purple. In panels a and b, the green dashed boxes represent the volumes used to reclassify the full dataset by heterogeneous refinement. The insets in panel c show the resolution estimation of the final map based on gold standard Fourier shell correlation (left), the conical FSC (middle) and the particle orientation distributions (right).

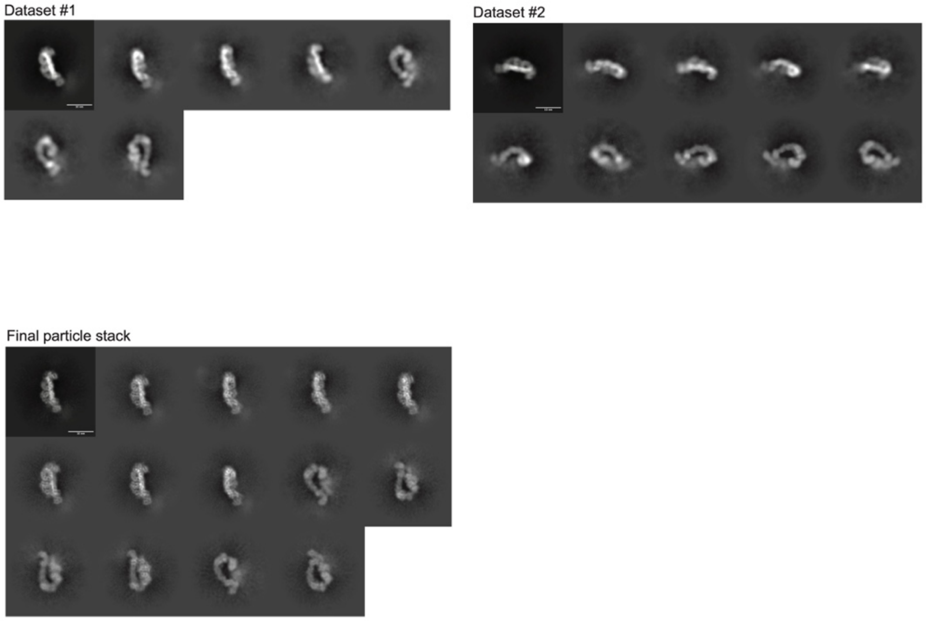

**Figure S4. 2D Classes from the SCFMA dataset.** Representative 2D classes from final particle stacks in datasets 1 and 2 and the combined datasets are shown.

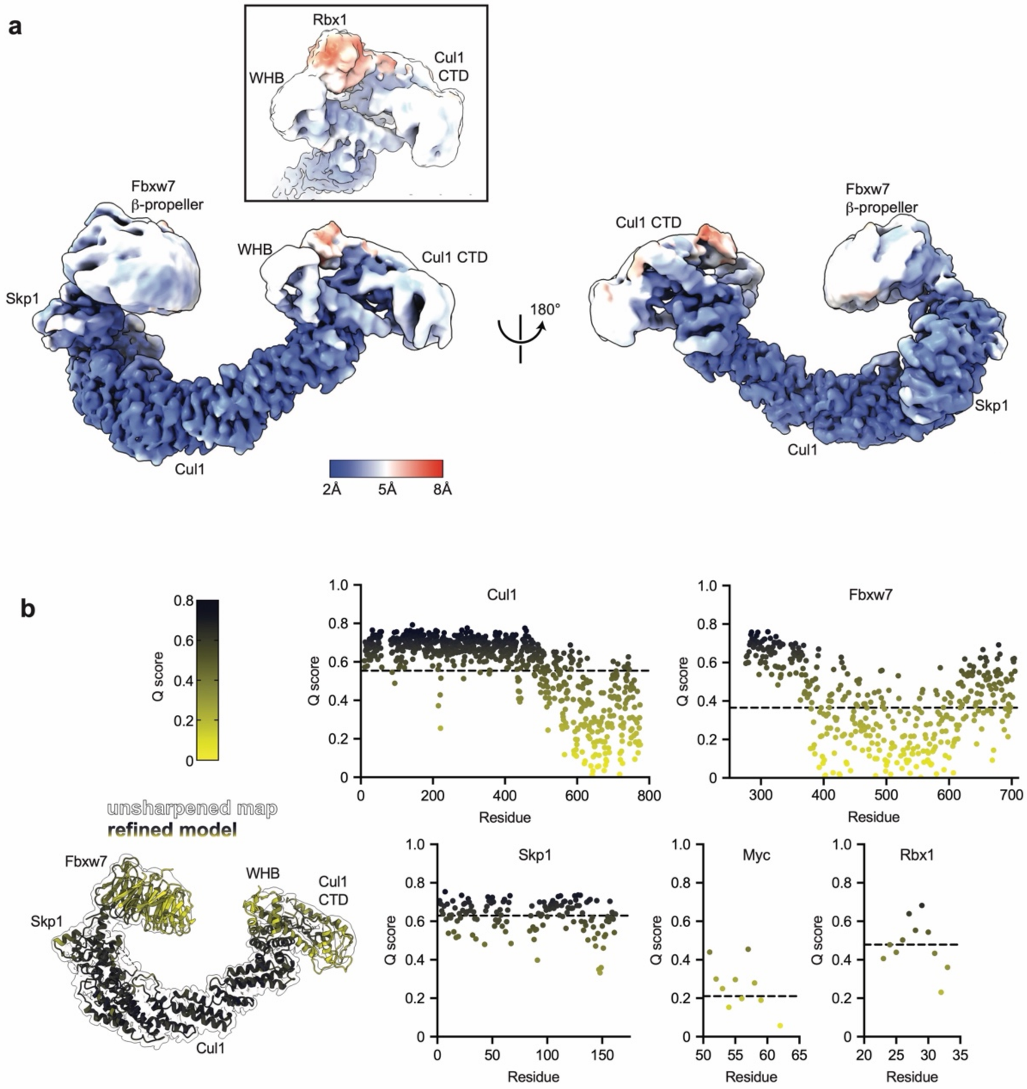

**Figure S5. Local resolution estimation and model/map correlations for the SCFM structure.** Two views of the SCFM structure are shown colored according to a local resolution estimation calculation (contour threshold 0.06) on a scale from 2 Å (blue) to 8 Å (red). The inset shows the Cul1 C-terminal domain (CTD) region at lower contour (0.0375) highlighting the presence of the poorly ordered RING domain of Rbx1. **b**) Q-scores of the refined model are graphed for each subunit on a scale of 0 (yellow) to 0.8 (dark gray) and are also plotted on the refined model with the map shown in white.

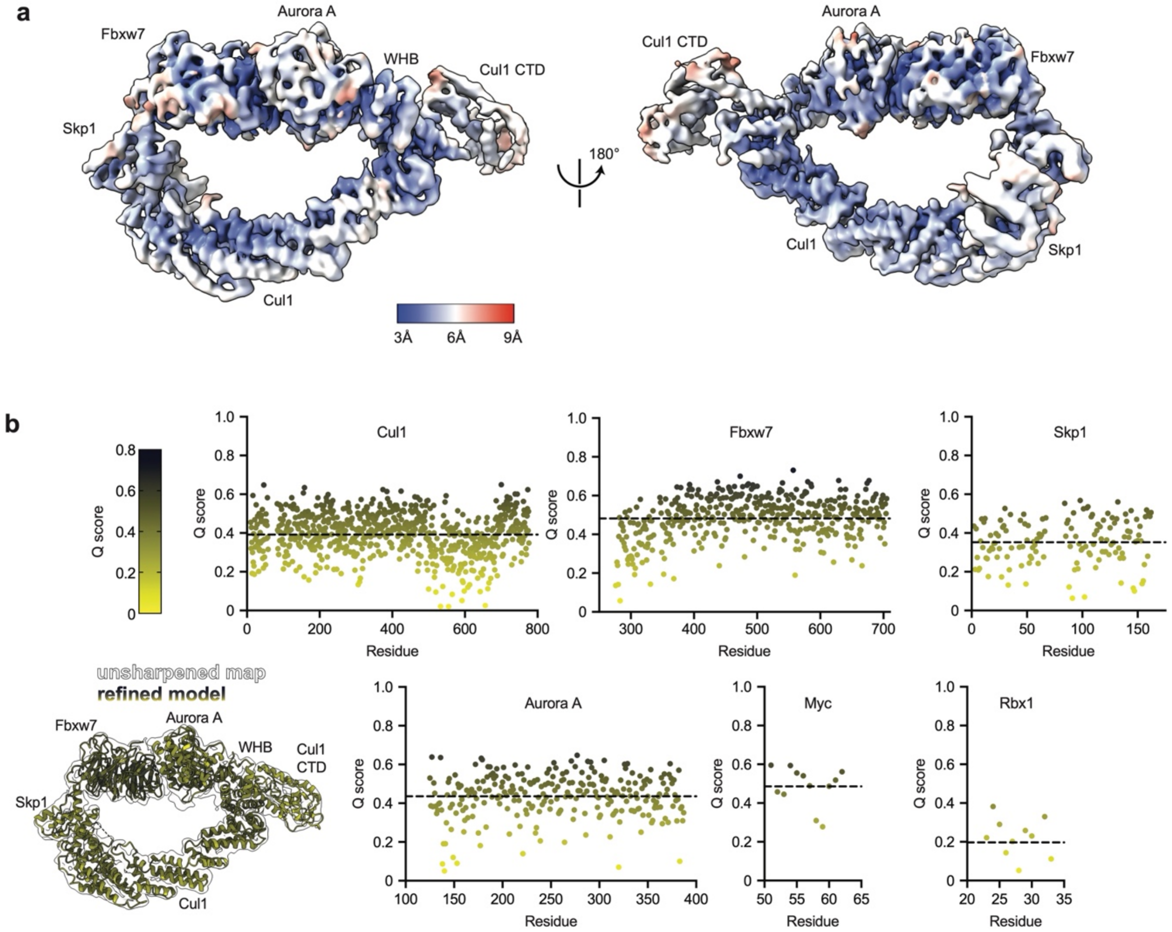

**Figure S6. Local resolution estimation and model/map correlations for the SCFMA structure. a**) Two views of the SCFMA structure are shown colored according to a local resolution estimation (contour threshold 0.075) on a scale from 3 Å (blue) to 9 Å (red). **b**) Q-scores of the refined model are graphed for each subunit on a scale of 0 (yellow) to 0.8 (dark gray), and are also plotted on the refined model with the map shown in white.

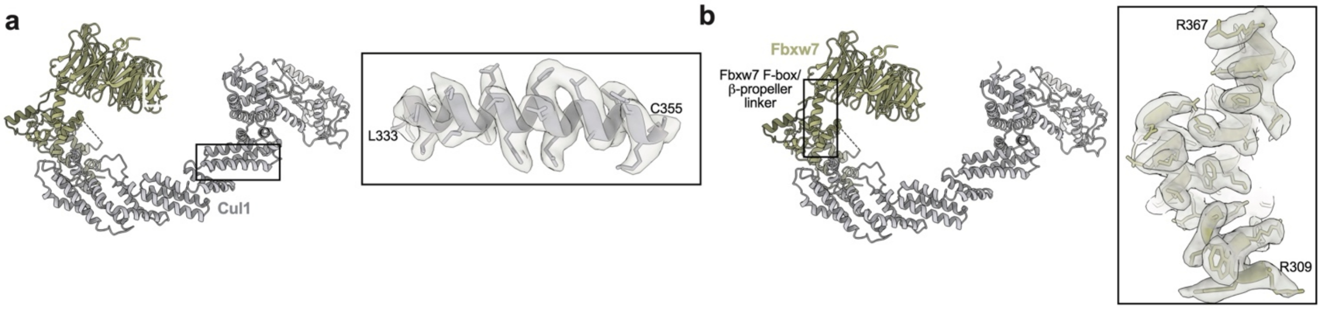

**Figure S7. Representative views of the SCFM density map.** Views of the SCFM density map are shown for an α-helix in the N-terminal domain of Cul1 (**a**) and for the Fbxw7 F-box and part of the helical linker that connects the F-box to the β-propeller domain (**b**).

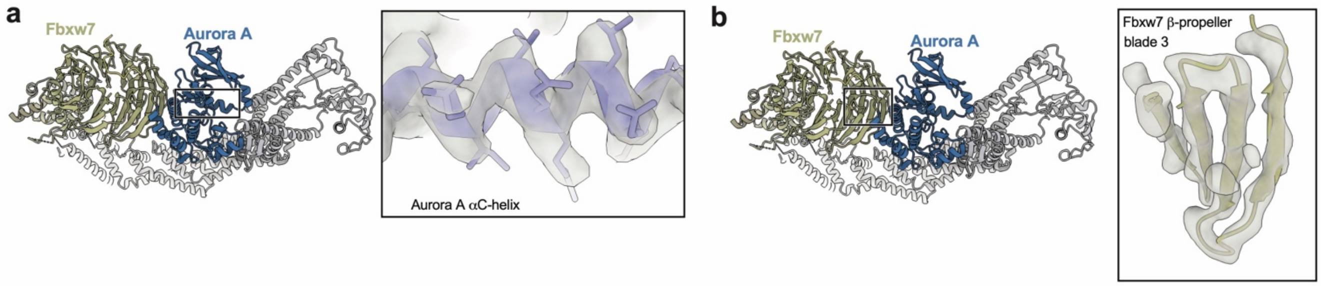

**Figure S8. Representative views of the SCFMA density map.** Views of the SCFMA density map are shown for the Aurora A αC-helix (**a**) and for blade 3 of the Fbxw7 β-propeller (**b**).

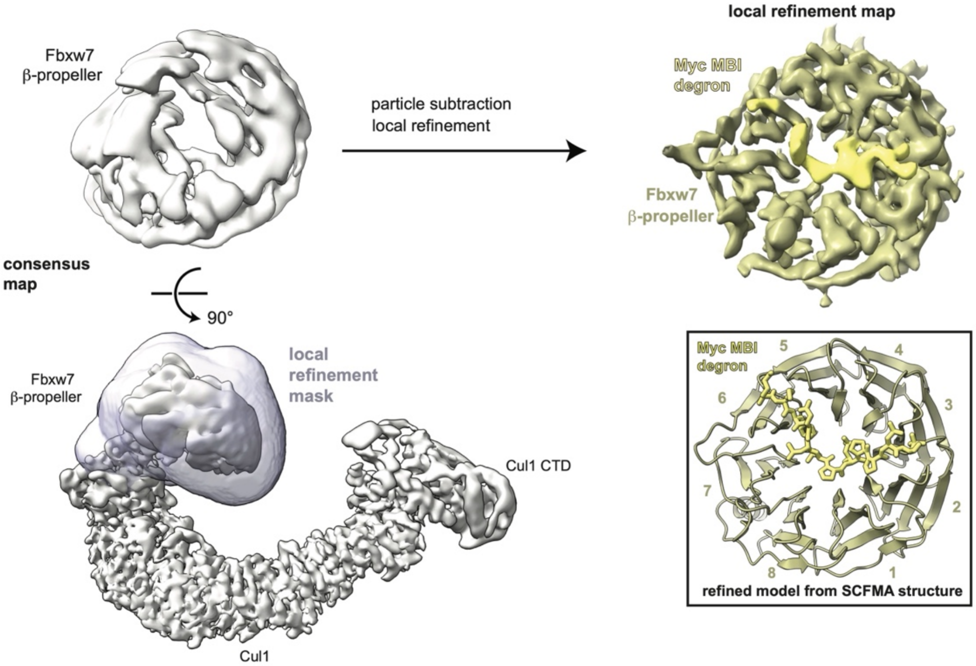

**Figure S9. Local refinement of the β-propeller domain of Fbxw7 in the SCFM structure.** On the left the consensus map for the SCFM structure is shown in gray with the mask used for local refinement shown in light blue. On the top the density maps are shown for the β-propeller domain of Fbxw7 before local refinement (left, gray) and after local refinement (right, β-propeller domain shown in brown and Myc MBI degron shown in yellow). The bottom right inset shows the corresponding top view of the refined model from the SCFMA structure with the Myc MBI degron segment shown in yellow for comparison.

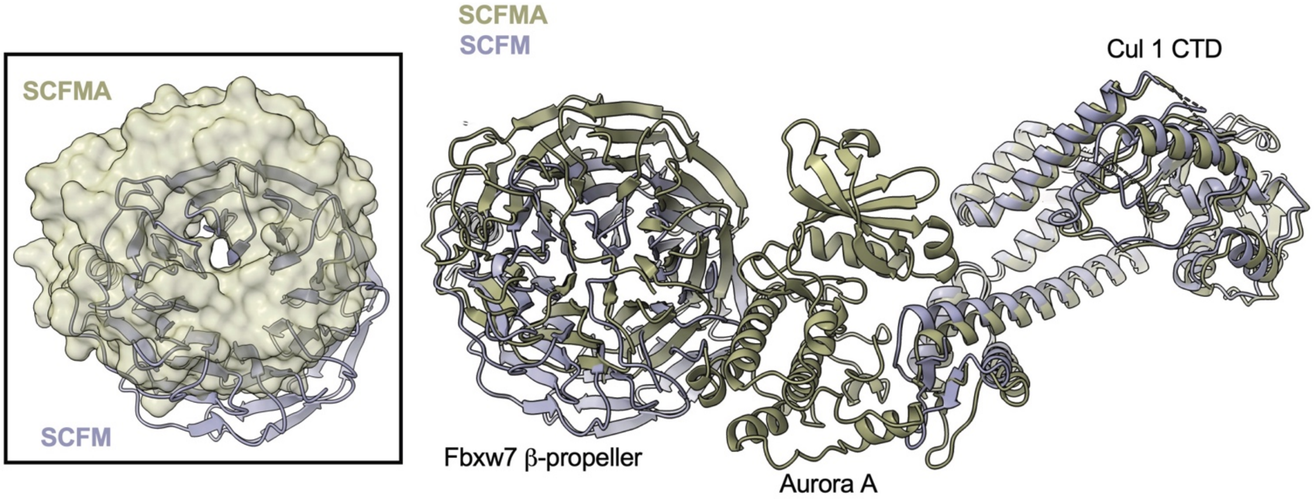

**Figure S10. The β-propeller domain of Fbxw7 shifts to accommodate Aurora A.** The SCFM (blue) and SCFMA (brown) structures are shown aligned on Cul1, demonstrating the shift in the position of the β-propeller domain. The inset shows the same view but with the β-propeller domain of the SCFMA structure shown as a surface representation.

| **Data Collection and Processing** | **SCFM** | **SCFMA** |
| --- | --- | --- |
| Voltage (kV) | 300 | 200 |
| Magnification | 105,000 | 165000.00 |
| Electron dose ($e^-/Å^2$) | 51.5 | 47.8 |
| Pixel size (Å) | 0.82 | 0.69 |
| Defocus range () | -0.8 to -2.2 | -0.8 to -2.0 |
| Number of Movies | 55,673 | 30,000 |
| Total Particle Images | 3,471,527 | 1,467,610 |
| **Map Reconstruction** | | |
| Final Particle Images (no.) | 1,914,385 | 40,745 |
| Symmetry imposed | C1 | C1 |
| Map resolution (Å) | 3.03 | 4.12 |
| FSC Threshold | 0.143 | 0.143 |
| Map Sharpening *B* Factor ($Å^2$) | 127.5 | 89.20 |
| **Refinement** | | |
| Model Resolution (Å) | 3.1 | 4.4 |
| FSC Threshold | 0.143 | 0.143 |
| Model Composition | | |
| Non-Hydrogen Atoms | 10,617 | 12,780 |
| Protein Residues | 1,313 | 1,576 |
| Residues Modeled | | |
| Aurora A | - | 125-387 |
| Cul1 | 10-58, 83-523, 533-574, 579-776 | 10-58, 83-523, 533-574, 579-776 |
| Fbxw7 | 276-336, 346-705 | 276-336, 346-705 |
| Myc | 51-62 | 51-62 |
| Rbx1 | 23-33 | 23-33 |
| Skp1 | 2-36, 43-67, 84-162 | 2-36, 43-67, 84-162 |
| *B* factors ($Å^2$) | | |
| Protein Residues | 81.04 | 143.90 |
| **Validation** | | |
| MolProbity Score | 2.15 | 1.92 |
| Clashscore | 10.61 | 11.08 |
| EMRinger Score | 2.29 | 1.15 |
| Ramachandran Plot | | |
| Preferred (%) | 94.6 | 94.8 |
| Allowed (%) | 5.3 | 5.2 |
| Outliers (%) | 0.1 | 0.0 |
| Rotamer Outliers (%) | 2.0 | 0.2 |
| Bond Deviation | | |
| Lengths (Å) | 0.003 | 0.003 |
| Angles (°) | 0.618 | 0.674 |

**Table 1. Data collection and refinement statistics for the SCFM and SCFMA structures.**
